# A Synergistic Nanobody Pair Induces Blue Fluorescence in Thermostable GFP

**DOI:** 10.64898/2026.12.08.772194

**Authors:** Tingting Li, Aimin Ni, Zhihao Yue, Wendi Wang, Dianfan Li

## Abstract

Green fluorescent proteins (GFPs) are indispensable tools for visualizing biological processes, and modulation of their fluorescence properties has enabled diverse applications in imaging and biosensing. Here, we report a synergistic nanobody pair, termed BluePair, that dramatically alters the fluorescence of thermostable GFP (TGP). Individually, the two nanobodies partially suppress green fluorescence, whereas simultaneous binding almost completely quenches green emission and promotes blue fluorescence under physiological conditions. Spectroscopic analyses show that BluePair shifts the apparent p*K*_a_ of TGP from 6.75 to 8.66, thereby stabilizing the protonated chromophore state. Surprisingly, despite inducing a dramatic spectral shift, BluePair causes no detectable rearrangement of the chromophore or its immediate hydrogen-bonding network. Instead, the two nanobodies bind on opposite sides of a solvent-accessible proton-relay channel and cooperatively stabilize an open configuration, promoting chromophore protonation and thereby favoring blue emission. Consistent with this mechanism, mutational disruption of the channel gate markedly increases the apparent p*K*_a_ of TGP. We further demonstrate applications of the BluePair-TGP system for monitoring stimulus-induced protein relocalization and establishing a pathway-specific cellular screening assay. Together, these findings establish a nanobody-based strategy for controlling fluorescent protein color output and expand the toolkit of genetically encoded reporters for imaging and cellular screening.

## INTRODUCTION

Green fluorescent proteins (GFPs) have revolutionized biological research by enabling genetically encoded visualization of proteins and cellular processes in living systems. The self-forming chromophore of GFP eliminates the need for exogenous cofactors, making GFP and its derivatives versatile reporters of protein localization, trafficking, expression, and dynamics (reviewed in ref. ^1^). Beyond its use as a generic reporter, GFP has been extensively engineered into variants^1^, and split and fusion systems^2,3^ that enable multicolor imaging^1^, biosensing^4–18^), detection of protein-protein interactions^19^, and monitoring of diverse cellular processes^20,21^. A key conceptual advance in this field has been the development of GFP-binding nanobodies as fluorescence modulators to alter their optical properties through conformational effects in a non-genetic, post-translational manner^22^.

Nanobodies, derived from the variable domains of camelid heavy-chain-only antibodies, are small (∼14 kDa) single-domain binders that combine high affinity with exceptional stability, including stability to the reducing environment of the cytosol, making them well suited as intracellular binders (intrabodies) (reviewed in refs. ^23,24^). Their small size and structural robustness also make them particularly suitable for in vitro selection technologies, including phage display^25^, yeast display^26^, and ribosome display^27,28^. Importantly, nanobodies often recognize conformational epitopes and can modulate protein function or stabilize specific structural states, making them powerful tools for mechanistic studies^24,29^.

Thermostable GFP (TGP), derived from the coral Azami Green^30^, is a heavily engineered^31–33^ fluorescent protein valued for its exceptional stability (*T*_m_ near boiling temperature) and folding efficiency. These properties have motivated the development of TGP-based color variants^34,35^ and have made TGP an attractive reporter in applications where high protein stability is required^36,37^. Despite these advantages, the molecular toolbox for modulating TGP fluorescence remains limited^38,39^ compared with that of canonical GFP variants, and strategies for externally controlling its spectral properties have yet to be established.

Here, we report a synergistic nanobody pair that dramatically modulates TGP fluorescence. The two nanobodies act cooperatively to suppress green fluorescence while promoting blue emission under physiological conditions. High-resolution structural and functional analyses reveal that this effect arises from stabilization of the protonated chromophore state through modulation of a solvent-accessible proton-relay channel, rather than direct rearrangement of the chromophore environment. This interaction shifts the apparent p*K*_a_ of TGP by nearly two pH units and enables a readily detectable color conversion from green to blue. We further demonstrate that this system can be used to monitor protein relocalization and to establish pathway-specific cellular screening assays. Together, these findings introduce a new mode of fluorescent protein regulation based on cooperative nanobody control of chromophore protonation.

## RESULTS

### Screening of two nanobodies that quench TGP green fluorescence

Previously^37^, we isolated TGP-binding synthetic nanobodies (sybodies) from three high-diversity ribosome display libraries^27^. This effort yielded a sub-library enriched through two rounds of phage display selection. To identify sybodies capable of modulating TGP fluorescence, TGP was incubated with periplasmic extracts from individual colonies in 96-well plates. Two clones, designated Bluebody 1 (Bb1) and Bluebody 2 (Bb2), markedly reduced TGP fluorescence and were readily identified both by fluorimetry (**Fig. 1a**) and by visual inspection under blue-light illumination (**Fig. 1b**). DNA sequencing revealed that Bb1 belongs to the Loop^27^ sybody family, whereas Bb2 is a Concave^27^ sybody (**Fig. S1a**).

**Fig. 1.**
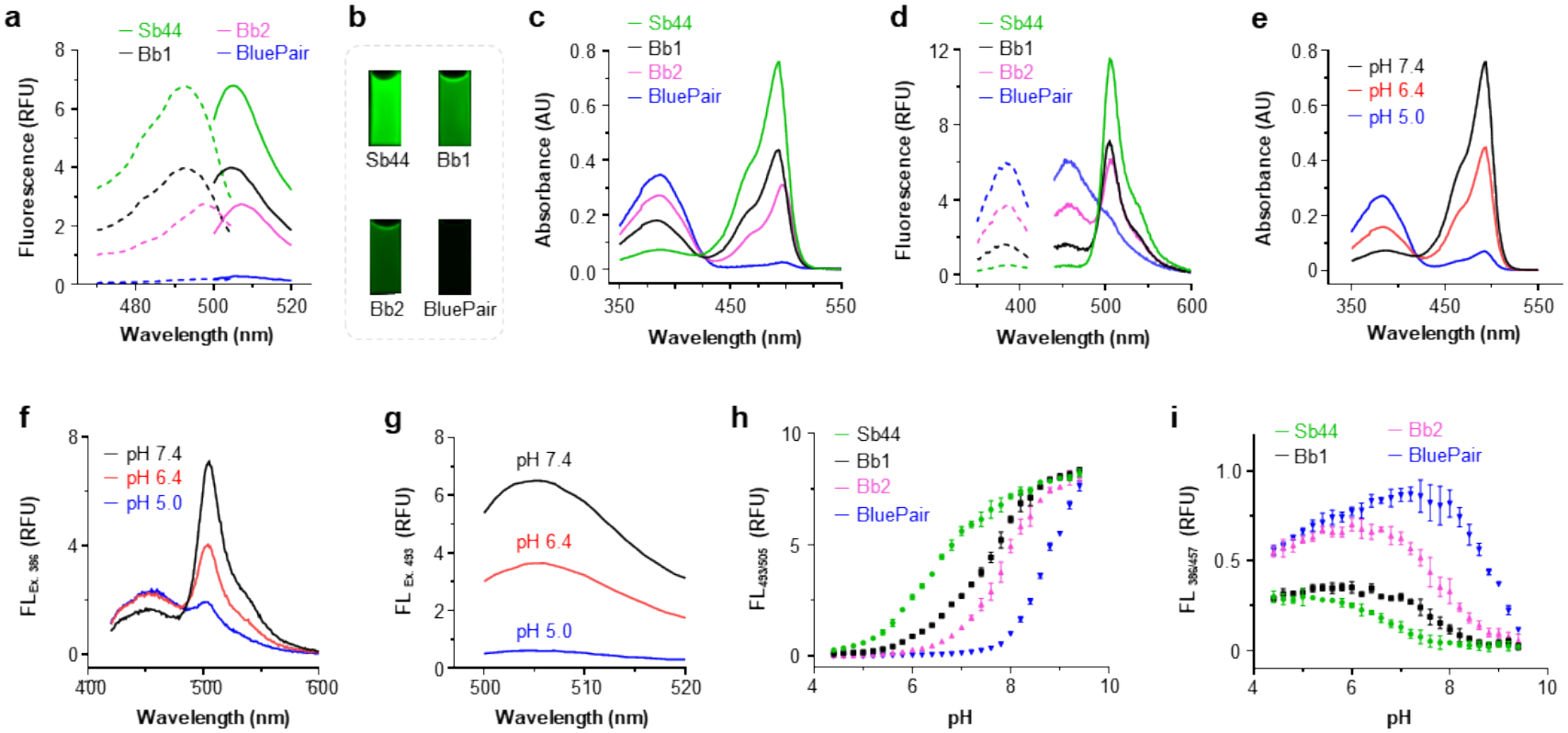
Spectroscopic characterization of Bluebody-mediated modulation of TGP fluorescence. **a** Excitation (dashed lines) and emission (solid lines) spectra of TGP excited and monitored through the conventional green fluorescence channel (excitation maximum near 493 nm) in the presence of Sb44 (green), Bb1 (black), Bb2 (magenta), or the BluePair (Bb1/Bb2) (blue) at pH 7.5. **b** Fluorescence image of TGP incubated with indicated nanobodies at pH 7.5. Images were captured from protein solution in a cuvette under blue-light illumination. **c** Absorbance spectra of TGP incubated with indicated nanobodies at pH 7.5. **d** Excitation (dashed lines) and emission (solid lines) spectra of the blue-emitting species (excitation maximum near 386 nm) for TGP incubated with the indicated nanobodies at pH 7.5. **e-g** Absorbance spectra (**e**), emission spectra upon 386-nm excitation (**f**), and emission spectra upon 493-nm excitation (**g**) of TGP under the indicated pH conditions. **h, i** pH titration curves of green fluorescence (**h**) and blue fluorescence (**i**) for TGP in the presence of indicated nanobodies. Data represent average ± s.d. from three independently prepared samples.

Detailed spectroscopic analysis showed that both nanobodies attenuated the characteristic green fluorescence of TGP, albeit to different extents. Bb1 reduced green fluorescence by 42%, whereas Bb2 caused a 61% reduction and induced a modest 3-nm red shift in the emission maximum (**Fig. 1a**). Similar trends were observed in absorbance (**Fig. 1c**) and excitation spectra (**Fig. 1a**). Whereas Bb1 had little effect on the absorbance and excitation maxima, Bb2 selectively red-shifted the longer-wavelength absorbance peak (A_493_) and the excitation maximum by 4 nm (**Fig. 1c, 1d**).

### Bb1 and Bb2 synergistically suppress green fluorescence

The similar effects of Bb1 and Bb2 on TGP fluorescence prompted us to investigate whether the two sybodies act independently or cooperatively. Assuming independent action, the combined reduction in fluorescence would be expected to be approximately 80%. Instead, simultaneous addition of Bb1 and Bb2 reduced green fluorescence by more than 95% (**Fig. 1a**), revealing a strong synergistic effect.

A similar trend was evident in the absorbance spectra. Whereas the A494 peak retained 58% and 39% of its original amplitude in the presence of Bb1 and Bb2, respectively, it was nearly abolished when both nanobodies were present, with only 3% of the original signal remaining (**Fig. 1c**). Thus, the two nanobodies cooperate to strongly suppress the population of the green-fluorescent chromophore state.

### BluePair promotes a blue-emitting state of TGP

Interestingly, the loss of the 494-nm absorbance peak was accompanied by a marked increase in a second absorbance peak centered at 386 nm. Bb1 and Bb2 increased A_386_ by 2.45-fold and 3.72-fold, respectively, whereas the combined effect reached a 4.74-fold increase (**Fig. 1c**). Unlike green fluorescence quenching, enhancement of the 386-nm absorbance peak was largely additive.

To determine the fluorescence properties associated with this newly enhanced absorbance peak, emission spectra were recorded using 386-nm excitation. For TGP alone, emission was dominated by green fluorescence, whereas blue fluorescence was detectable only at low intensity (**Fig. 1d**). Binding of either Bb1 or Bb2 alone increased blue emission peaking at 457 nm, but green fluorescence remained predominant (**Fig. 1d**). In contrast, simultaneous binding of both nanobodies (hereafter named BluePair) shifted the emission profile strongly toward blue fluorescence, with the 457-nm peak exceeding the residual 505-nm emission by approximately twofold (**Fig. 1d**). Thus, BluePair does not completely eliminate green fluorescence but instead changes the dominant emission output from green to blue. Finally, consistent with the absorbance profile, excitation spectra with the 457-nm emission exhibited a maximum at 386 nm (**Fig. 1d**).

### BluePair modulate TGP fluorescence by shifting apparent chromophore p*K*_a_

The coexistence of excitable 386-nm and 494-nm absorbance peaks in TGP is reminiscent of the photophysical behavior of wild-type jellyfish GFP (wtGFP), in which the protonated (neutral phenol) and deprotonated (anionic phenolate) chromophore states absorb at distinct wavelengths^1^. To investigate whether the 386-nm absorbance peak of TGP similarly reflects a protonated chromophore species, we performed pH titration experiments.

Progressive acidification increased the 386-nm absorbance peak at the expense of the 494-nm peak (**Fig. 1e**), indicating a pH-dependent equilibrium between two chromophore species. Consistent with this interpretation, blue fluorescence (386/457) increased as pH decreased, whereas green fluorescence excited at either 386 nm (**Fig. 1f**) or 493 nm (**Fig. 1g**) progressively diminished. By analogy with wtGFP, the simplest interpretation is that the species absorbing at 386 nm corresponds to the neutral phenol form of the chromophore, whereas the species absorbing at 493 nm represents the anionic phenolate form.

The discovery of this prominent blue-emitting state prompted us to ask whether Bb1 and Bb2 modulate fluorescence by altering the protonation equilibrium of the chromophore. We therefore repeated the pH titration experiments in the presence of Bb1, Bb2, or both (**Fig. 1h, 1i**). The apparent p*K*_a_ increased from 6.75 for free TGP to 7.46 and 7.89 in the presence of Bb1 and Bb2, respectively, and was further shifted to 8.66 when both nanobodies were present. These results indicate that nanobody binding stabilizes the protonated chromophore state and that the two nanobodies act cooperatively to promote chromophore protonation.

Consistent with this model, BluePair almost completely suppressed the 493/505 green fluorescence signal below pH 7.0 (**Fig. 1h**), whereas the 386/457 blue fluorescence remained near maximal levels even at pH 8.0 (**Fig. 1i**). Thus, BluePair broadens the pH range over which the protonated chromophore predominates, explaining its ability to promote blue fluorescence under physiological conditions and suggesting that the blue-fluorescence system should remain functional across diverse intracellular environments.

### Molecular details for Bluebody-TGP interactions

To elucidate the molecular basis of Bluebody recognition and gain structural insights into bluebody-induced fluorescence modulation, we determined crystal structures of the Bb1-TGP and Bb2-TGP complexes. The Bb1-TGP complex crystallized in the *C*2 space group and diffracted to 2.17 Å resolution, whereas the Bb2-TGP complex crystallized in *P*2_1_2_1_2_1_ and diffracted to 1.93 Å resolution (**Table S1**).

We also obtained crystals of the Bb1-Bb2-TGP complex; however, their diffraction quality was insufficient for structure determination. Reasoning that a more globular assembly might facilitate tighter crystal packing, we introduced Sb44, a TGP-binding sybody that does not alter TGP fluorescence, as a crystallization chaperone. This strategy yielded well-diffracting crystals of the Bb1-Bb2-Sb44-TGP complex in the *I*222 space group across a broad range of pH conditions corresponding to different regions of the fluorescence titration profile (**Fig. 1h, 1i**, **Table S1**). Structures were determined at 1.94 Å, 1.91 Å, and 1.80 Å resolution for crystals grown at pH 7.2, 8.5, and 9.0, respectively. To obtain a low-pH structure, crystals grown at pH 7.2 were soaked in buffer at pH 5.5, yielding a 1.79 Å dataset. Unless otherwise stated, the pH 7.2 structure is used to describe the overall architecture of the BluePair complex. As a reference, crystal structures of unbound TGP were also determined at pH 4.5 and pH 7.0 in the *C*2 space group at resolutions of 1.70 Å and 1.65 Å, respectively (**Table S1**).

The asymmetric unit of the Bb1-TGP crystal contains two nearly identical heterodimers, with an all-atom root mean square deviation (RMSD) of 0.15 Å. Chain A (TGP) and chain C (Bb1) were therefore used for structural analysis. Bb1 binds one end of the TGP β-can, contacting strands β7, β10, and β11 and burying 687 Å^2^ of solvent-accessible surface area (**Fig. 2a**). All three complementarity-determining regions (CDRs) contribute to the interaction. The relatively short CDR1 and CDR2 pack against one side of the β-can, forming four hydrogen bonds and one salt bridge with TGP (**Fig. 2b**). In contrast, the longer CDR3 extends toward the top of the barrel and inserts into a shallow surface groove. Here, Bb1 Asp100 forms a salt bridge with TGP Lys138, while the backbone carbonyl of Bb1 Ala104 hydrogen bonds with TGP Tyr204 and His200 (**Fig. 2b**). Together, these interactions anchor Bb1 at the rim of the β-can and position its CDR3 at the apex of the TGP scaffold.

**Fig. 2.**
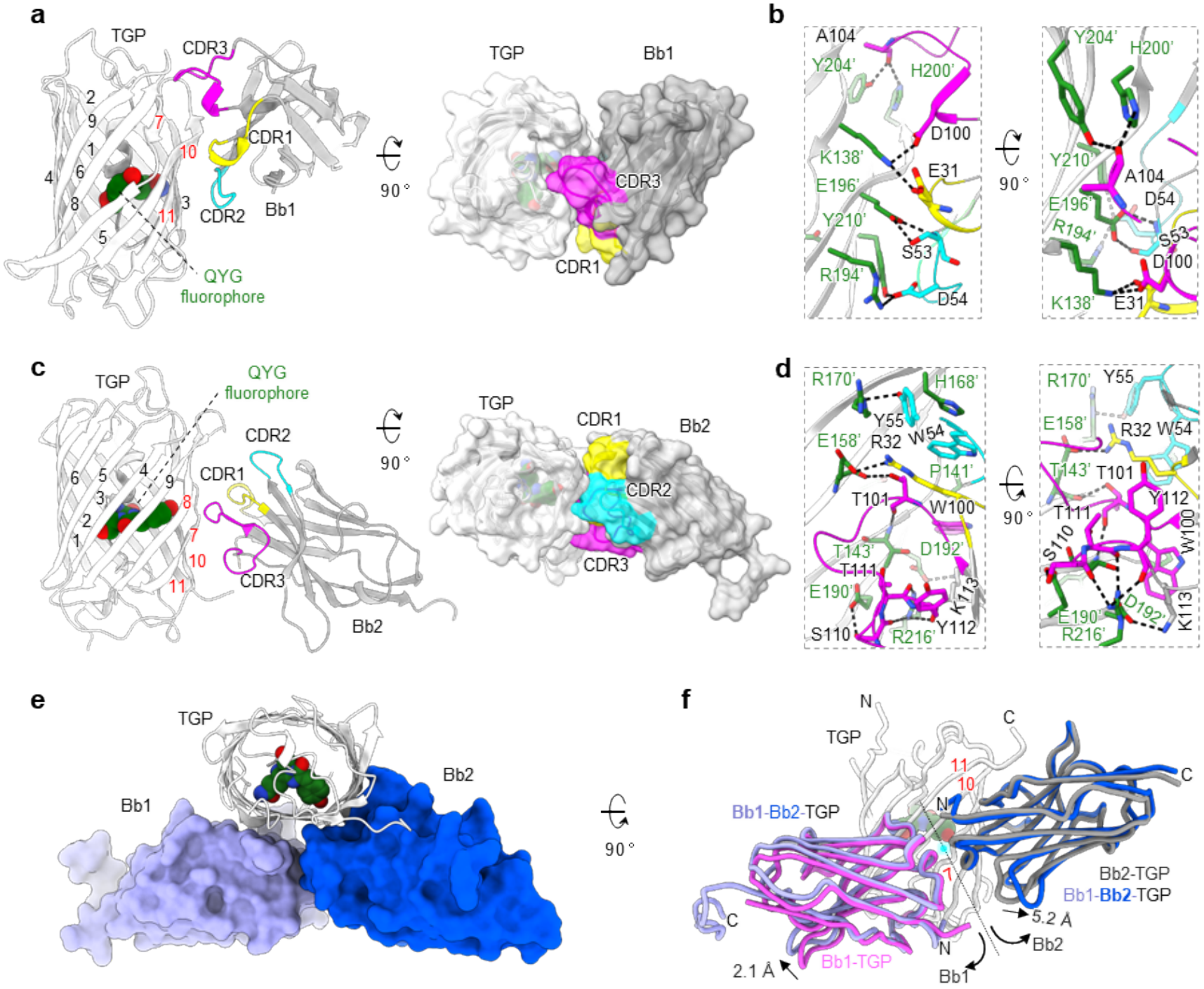
Crystal structures of TGP bound with Bluebodies. **a, b** Overall structure (**a**) and detailed interactions (**b**) of the Bb1-TGP complex. **c, d** Overall structure (**c**) and detailed interactions (**d**) of the Bb2-TGP complex. **e** Overall structure of the BluePair-TGP complex. Sb44, which was used as a crystallization chaperone, is omitted for clarity. **f** Structural comparison between individually bound nanobody complexes (Bb1-TGP and Bb2-TGP) and the BluePair-TGP complex. TGP is shown in white. Dashed lines indicate hydrogen bonds or salt bridges within 3.4 Å.

The Bb2-TGP structure similarly contains two nearly identical heterodimers in the asymmetric unit (all atom RMSD = 0.14 Å). Chain A (TGP) and chain C (Bb2) were used for structural analysis. Interestingly, Bb2 binds the opposite end of the same β-can face recognized by Bb1, engaging strands β7, β8, β10, and β11 and burying 764 Å^2^ of solvent-accessible surface area (**Fig. 2c**). All three CDRs participate in target recognition. Bb2 Arg32 forms a salt bridge with TGP Glu158, while its aliphatic portion packs against Bb2 Trp54. Bb2 Tyr55 further stabilizes the interface through a hydrogen bond with TGP Arg170 (**Fig. 2d**). The extended CDR3 establishes an extensive hydrogen-bonding network. Bb2 Thr101 forms two hydrogen bonds with TGP Thr143 and Glu158, whereas Bb2 Ser110 engages TGP Glu190 and Arg216. Additional contacts are contributed by hydrogen bonding between Bb2 Thr111 and TGP Arg216, as well as Bb2 Tyr112 and TGP Asp192. Notably, Bb2 Lys113, a framework residue that was randomized during library construction, forms a salt bridge with TGP Asp192, further reinforcing the interaction (**Fig. 2d**).

The relative positioning of the two Bluebodies becomes apparent in the quaternary Bb1-Bb2-Sb44-TGP assembly. Consistent with the individual complex structures, Bb1 and Bb2 occupy opposite ends of the same β-can face, whereas Sb44 binds the opposite side of TGP (**Fig. S2**). For clarity, Sb44 is omitted from subsequent structural illustrations. In the ternary BluePair-TGP complex, the two nanobodies converge on the β-can in a head-to-head arrangement and form a direct interface with a buried surface area of 162 Å^2^ (**Fig. 2e**).

Notably, comparison with the individual Bb1-TGP and Bb2-TGP structures reveals substantial rigid-body rearrangements of the two bluebodies upon simultaneous binding. Specifically, the Bluebodies shift away from one another, with strand β7 serving as an apparent pivot point (**Fig. 2f**). Thus, although Bb1 and Bb2 bind non-overlapping epitopes, formation of the BluePair complex is accompanied by mutual repositioning of the two nanobodies on the TGP surface.

### Bluebody binding does not induce detectable rearrangement of the fluorophore environment

Contrasting to the drastic fluorescence changes upon Bb1/Bb2-binding, structural comparison revealed virtually no changes in the chromophore environment upon binding of Bb1 and/or Bb2. Across structures spanning the full pH titration range (**Fig. 1h, 1i**), the hydrogen-bonding network surrounding the chromophore remained remarkably conserved (**Fig. 3a**). Specifically, the chromophore itself, the five coordinating water molecules, and the surrounding residues, including Gln38, Thr58, Pro59, Arg66, Trp89, Arg91, Leu119, Glu140, Ser142, Met159, His193, and Glu211, are essentially superimposable in structures of free TGP (pH 4.5 and 7.0), Bb1-TGP (pH 7.0), Bb2-TGP (pH 8.0), and BluePair-bound TGP (pH 5.5, 7.2, 8.5, and 9.0) (**Fig. 3a**).

**Fig. 3.**
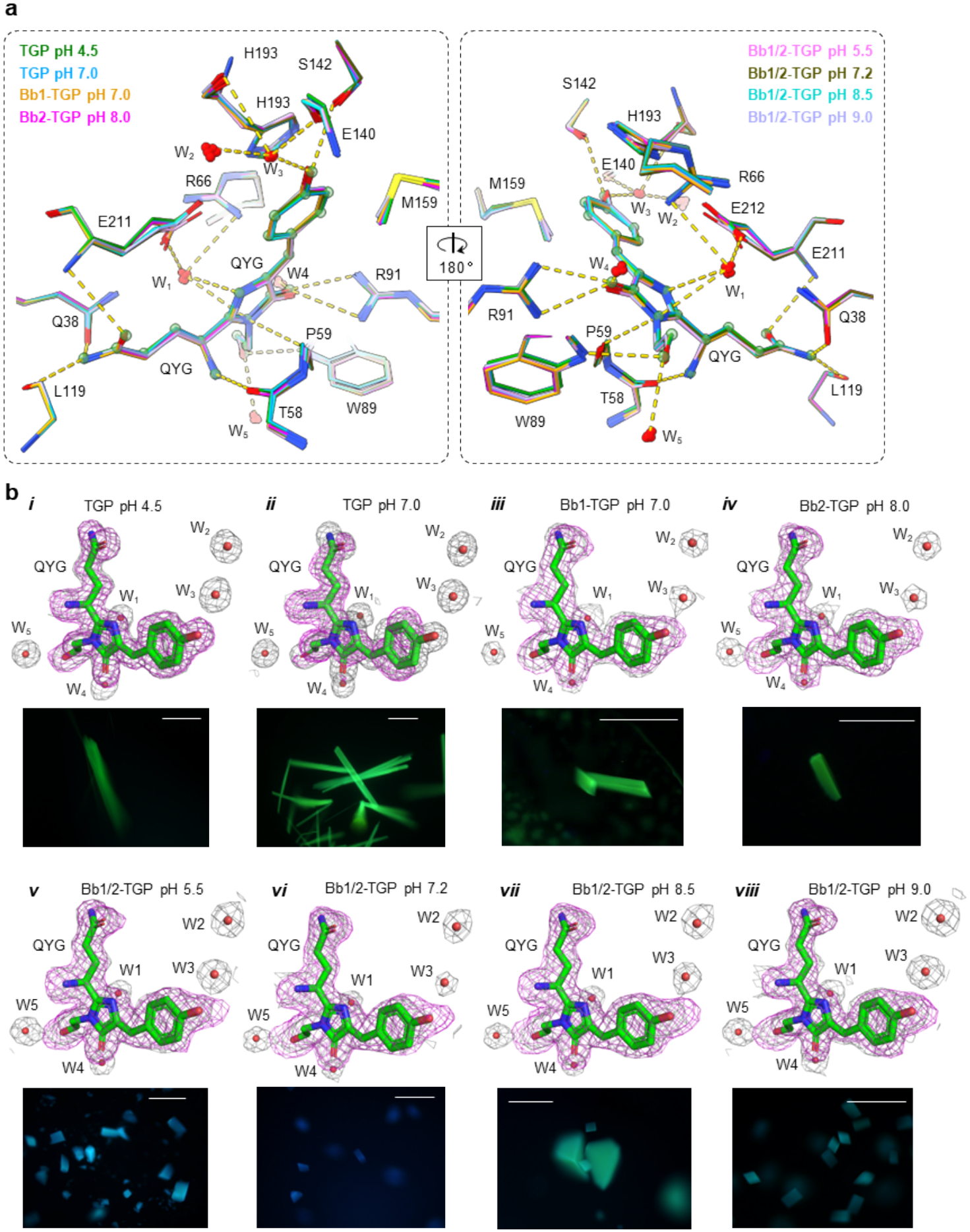
The TGP chromophore adopts a nearly identical configuration across pH conditions and nanobody-bound states. **a** Superposition of chromophore environments from the indicated TGP structures. Chromophores, nearby residues, and associated water molecules are shown. Water molecules are numbered as indicated. Dashed lines indicate hydrogen bonds within 3.4 Å. **b** Electron density maps (top) and corresponding crystal fluorescence images (bottom) for the indicated structures. *F*_o_–*F*_c_ omit maps are shown in magenta (3.0σ) and 2*F*_o_–*F*_c_ maps in grey (1.0σ). All crystal images were acquired using identical imaging settings. Scale bar, 200 μm.

Importantly, the fluorescence properties of these crystals qualitatively mirrored those observed in solution (**Fig. 3b**, **Fig. S3**), suggesting that the crystallographic structures faithfully capture the relevant fluorescent states. For example, TGP crystals grown at pH 4.5 displayed substantially weaker fluorescence than those at pH 7.0, despite all images being acquired using identical illumination and imaging settings. Likewise, Bb2-bound crystals fluoresced less intensely than Bb1-bound crystals, consistent with the stronger fluorescence-quenching effect of Bb2 in solution. Finally, crystals containing BluePair emitted readily detectable blue fluorescence, with the blue signal becoming progressively stronger at lower pH values (**Fig. 3b, Fig. S3**). Taken together, these observations indicate that the dramatic fluorescence changes induced by BluePair occur without detectable rearrangement of the chromophore or its immediate hydrogen-bonding environment.

### BluePair modulates chromophore protonation through a proton relay channel

The lack of structural changes around the chromophore prompted us to examine regions adjacent to the phenolic hydroxyl group in greater detail. Unlike GFP, whose β-can forms a nearly impermeable shell around the chromophore (**Fig. S4a**), TGP contains a small opening in the barrel wall (**Fig. 4a**, **Fig. S4b**). Strikingly, this opening is located precisely along the trajectory of the chromophore hydroxyl group. In all TGP structures reported here, two ordered water molecules (W_2_ and W_3_) connect the chromophore to the bulk solvent through this opening (**Fig. 3a**, **4a**), establishing a continuous hydrogen-bonding pathway. We therefore refer to this opening as a proton relay channel.

**Fig. 4.**
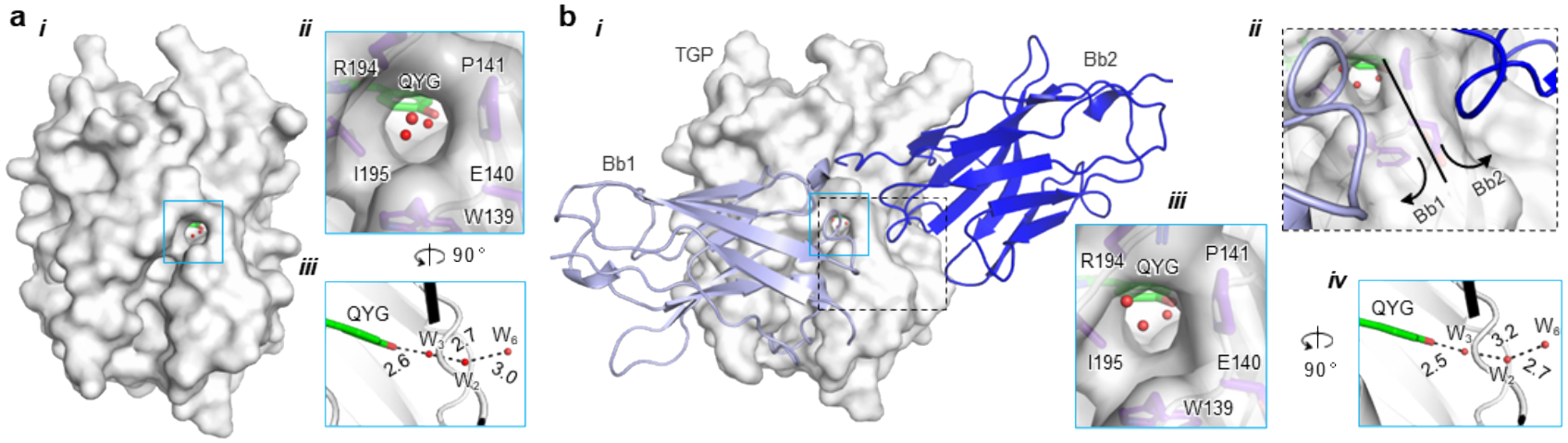
Structural basis for BluePair-mediated modulation of chromophore protonation. **a, b** Overview and expanded view of the channel in free TGP (**a**) and BluePair-bound TGP (**b**). Water molecules located in the channel are labeled with subscript numbers. The QYG chromophore is shown as green sticks.

Remarkably, Bb1 and Bb2 bind on opposite sides of the channel (**Fig. 4b**). We hypothesized that BluePair increases the apparent p*K*_a_ of TGP by stabilizing an open configuration of the channel. In the absence of bound nanobodies, local structural fluctuations may transiently constrict the channel, disrupting solvent access and limiting proton exchange with the chromophore. Binding of the Bluebodies would restrict these motions and thereby maintain a solvent-accessible pathway that favors chromophore protonation.

Several observations support this model. First, Azami Green (AG), the tetrameric parental protein from which TGP was derived, exhibits substantially greater pH resistance with a reported p*K*a of approximately 5.0 ^ref. 30^. Examination of the AG crystal structure^35^ revealed that only two of the four protomers display an open solvation channel (**Fig. S5b**). Moreover, even in these protomers, the water molecules corresponding to W_2_ and W_3_ are separated by approximately 3.7 Å, a distance unfavorable for efficient proton relay. In contrast, W_2_ and W_3_ form a continuous hydrogen-bonding connection in all TGP structures reported here (**Fig. S5a**). Second, the region surrounding the proton relay channel interacts with a C-terminal segment in AG that was removed during monomerization engineering^33^ and is absent from our crystallization construct. This interaction may further restrict channel opening in AG and contribute to its lower p*K*_a_.

The structural arrangement of BluePair provides a plausible explanation for its synergistic effect. Bb1 and Bb2 anchor to opposite sides of the proton relay channel and adopt a head-to-head configuration above the β-can. Comparison of the ternary and binary complexes revealed that simultaneous binding causes the two nanobodies to push away from one another, with β7 serving as a pivot point (**Fig. 2f**). We propose that this cooperative motion acts analogously to a surgical retractor, widening and stabilizing the proton relay channel in an open configuration. Such a mechanism would explain why the combined effect of BluePair on chromophore protonation greatly exceeds the level predicted from the individual effects of Bb1 and Bb2 assuming independent action.

To test this model, we mutated Pro141, a residue that forms part of the solvation-channel gate. Owing to its rigid cyclic structure and bulky backbone geometry, proline replacement was expected to increase channel flexibility and enlarge the channel opening. Among several substitutions tested, P141D showed a drastic reduction of green fluorescence at pH 7.4 (**Fig. S6a**). Detailed characterization of this variant revealed an apparent p*K*_a_ of approximately 8.9 (**Fig. S6b**), close to that of BluePair-bound TGP. Together, these results provide strong evidence that BluePair modulates TGP fluorescence by regulating the accessibility of the solvation channel and thereby shifting the protonation equilibrium of the chromophore.

### Using BluePair to monitor protein translocation

Subcellular compartmentalization is fundamental to cellular regulation, and many signaling pathways operate through stimulus-dependent protein relocalization. We therefore investigated whether BluePair could be used as a genetically encoded reporter for protein trafficking between cellular compartments.

To this end, we generated a stable HEK293 cell line expressing nuclear-localized BluePair fused to mCherry. As a model cargo, TGP was fused to the ligand-binding domain of the estrogen receptor and transiently expressed in these cells. In this system^22^, addition of tamoxifen triggers translocation of the fusion protein from the cytosol to the nucleus.

Fluorescence microscopy confirmed that BluePair was confined to the nucleus (**Fig. 5a**), whereas TGP fluorescence was initially restricted to the cytoplasm (**Fig. 5b, Fig. S7**). In the absence of 4 hydroxyl tamoxifen (4-HT), no blue fluorescence was detected in the nucleus (**Fig. 5b**). Upon 4-HT treatment, however, nuclear blue signal emerged, accompanied by the disappearance of green fluorescence from the cytosol (**Fig. 5**), indicating that TGP had translocated into the nucleus and engaged with BluePair. These results demonstrate that the BluePair-TGP system can report stimulus-induced protein relocalization through a readily detectable fluorescence color change. Unlike the previously reported GFP enhancer/minimizer system, which relies on changes in fluorescence intensity^22^, BluePair generates a distinct color conversion from green to blue, providing a simple and intuitive means to monitor protein trafficking between cellular compartments.

**Fig. 5.**
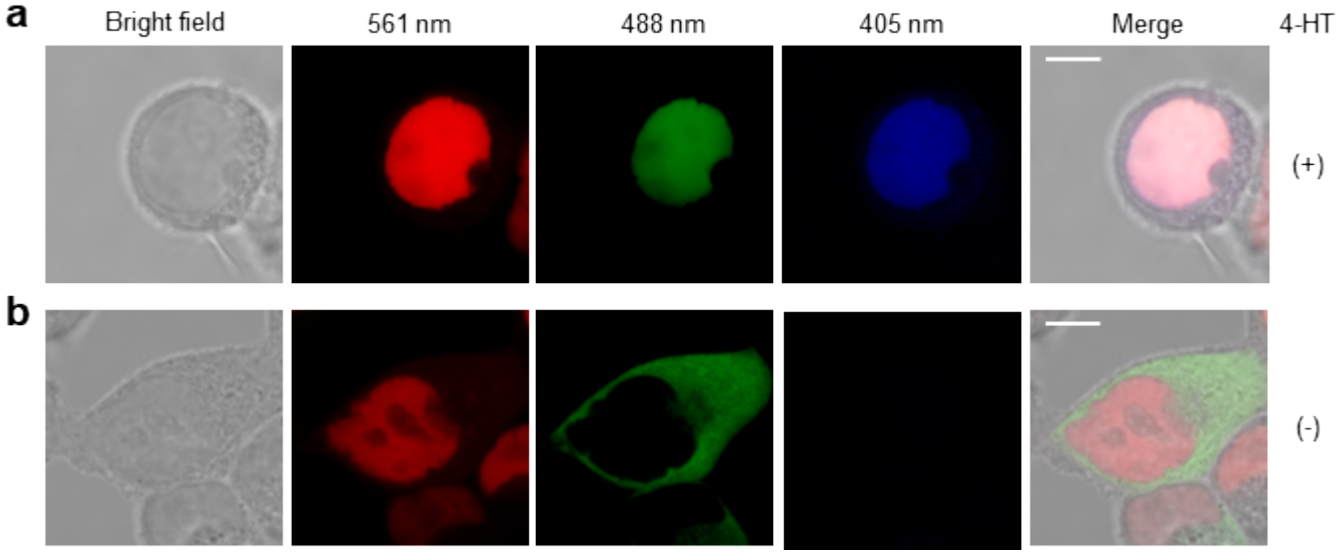
Monitoring stimulus-induced protein relocalization using the BluePair–TGP system. **a, b** Bright field and fluorescence images of cells treated with (**a**) or without (**b**) 4-hydroxyl tamoxifen (4-HT). Blue fluorescence reports interaction between TGP and nuclear-localized BluePair following ligand-induced nuclear translocation. Bar, 10 μm.

### Proof-of-principle for a high-throughput drug screening

We next explored whether BluePair could serve as a reporter of cellular pathway activity. Glycosylphosphatidylinositol anchored protein (GPI-AP) biosynthesis represents an attractive target for antifungal drug discovery^40–42^, and disruption of this pathway causes characteristic defects in the trafficking and surface delivery of GPI-APs^42^. We reasoned that BluePair could be used to distinguish properly trafficked proteins from intracellularly retained proteins and thereby provide a pathway-specific readout of GPI-AP biosynthesis.

To test this concept, we engineered a yeast reporter strain^26^ expressing TGP as a GPI-anchored surface protein (see Methods). Under normal conditions, TGP^GPI^ is efficiently transported to the cell surface, where extracellular BluePair can bind and quench its fluorescence, resulting in a reduced flow cytometry signal. In contrast, inhibition of GPI-anchor biosynthesis is expected to prevent surface delivery of TGP, resulting in intracellular accumulation of TGP (TGP^cytosol^), which remains inaccessible to BluePair-mediated quenching (**Fig. 6a**).

**Fig. 6.**
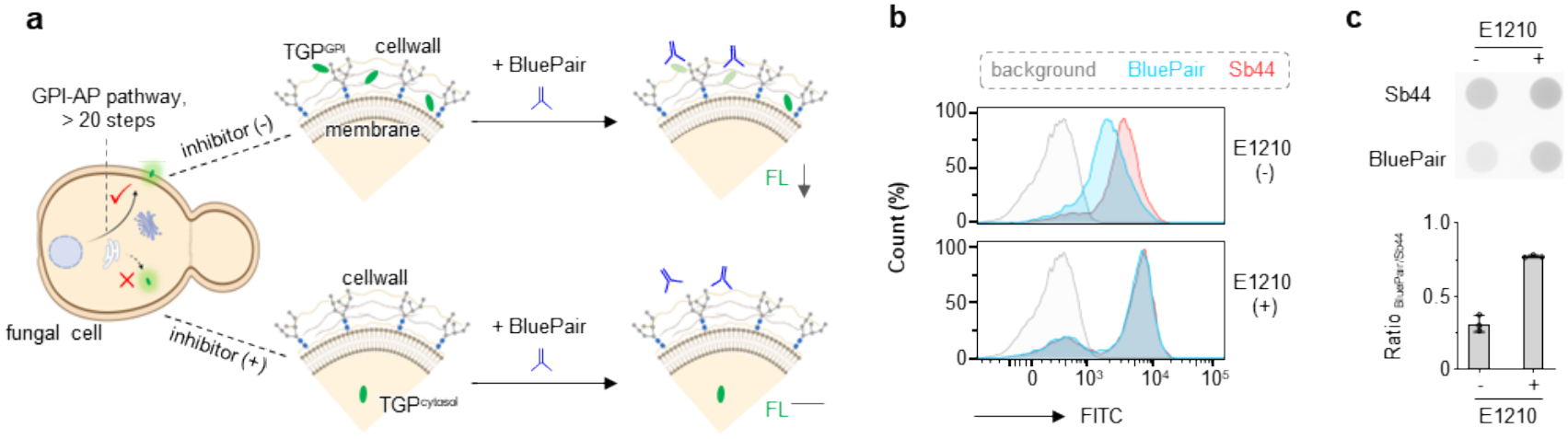
A BluePair-based reporter assay for GPI-anchor biosynthesis. **a** Schematic of the assay. In untreated yeast cells, surface-displayed GPI-anchored TGP (TGP^GPI^) is accessible to BluePair, resulting in fluorescence (FL) modulation. Inhibition of GPI-anchor biosynthesis prevents surface delivery of TGP, rendering it inaccessible to BluePair and preserving fluorescence. **b,** Flow cytometry analysis of wild-type yeast (grey) and cells expressing TGP^GPI^ stained with BluePair (cyan) or Sb44 (orange), in the absence (top) or presence (bottom) of the GPI-AP synthesis inhibitor E1210. **c** Representative fluorescence images (top) and quantification of the BluePair-to-Sb44 integrated fluorescence intensity ratio (bottom) in yeast cells treated with or without E1210.

Consistent with this design, BluePair staining reduced the fluorescence signal of untreated cells expressing GPI-anchored TGP (**Fig. 6b**). In contrast, treatment with E1210, the active ingredient of the Phase III-drug fosmanogepix that inhibits the essential GPI biosynthetic enzyme Gwt1^43^, abolished the effect of BluePair staining. Under these conditions, TGP fluorescence remained unchanged regardless of BluePair treatment (**Fig. 6b**), indicating intracellular retention of the reporter protein (**Fig. 6a**).

To evaluate whether the assay could be adapted to a simpler screening workflow, we also quantified fluorescence by directly imaging the 96-well plate (**Fig. 6c**). In untreated cells, BluePair reduced the green fluorescence signal by approximately 75%, whereas only a ∼25% reduction was observed following E1210 treatment. Although the dynamic range was smaller than that obtained by flow cytometry, the two conditions remained readily distinguishable.

These findings establish a proof-of-principle screening platform for identifying inhibitors of GPI-AP biosynthesis. Unlike conventional growth-based assays, which often fail to distinguish target-specific inhibition from general cytotoxicity, the BluePair reporter directly monitors pathway output. Given that fungal GPI-AP biosynthesis involves more than twenty enzymatic steps, this strategy could provide a versatile high-throughput approach for discovering compounds acting on multiple targets within this clinically validated pathway. More generally, the ability of BluePair to selectively modulate the fluorescence of accessible TGP molecules suggests a versatile strategy for converting protein localization and trafficking events into quantitative fluorescence readouts.

## DISCUSSION

In this study, we identified a synergistic nanobody pair, Bb1 and Bb2, that allow a green fluorescent protein to emit blue light under physiological conditions. Spectrometry analyses reveal that BluePair-binding increases the apparent chromophore p*K*_a_ from 6.75 to 8.66, thereby stabilizing the protonated chromophore state. Structural and mutational analyses further suggest that this effect arises from cooperative modulation of a solvent-accessible channel that connects the chromophore to the bulk solvent. Beyond revealing a previously unrecognized mechanism for regulating fluorescent protein photophysics, we demonstrate that the BluePair-TGP system can be applied to monitor protein relocalization and to establish pathway-specific cellular screening assays.

The photophysical basis of BluePair function appears to be rooted in an intrinsic but previously unappreciated property of TGP. Similar to wild-type GFP (wtGFP), TGP exists in equilibrium between protonated and deprotonated chromophore states. In wtGFP, excitation of the protonated chromophore initially generates blue fluorescence; however, rapid (picoseconds scale) excited-state proton transfer (ESPT) converts the chromophore into the emissive anionic state, resulting in predominantly green fluorescence^1,44^. By contrast, TGP exhibits readily detectable blue fluorescence at acidic pH. Our data suggest that TGP still undergoes ESPT, but with lower efficiency than wild-type GFP, allowing a significant fraction of excited protonated chromophores to emit blue light before proton transfer occurs. BluePair exploits this intrinsic property by shifting the equilibrium toward the protonated chromophore, thereby increasing the contribution of blue fluorescence under physiological conditions.

A notable aspect of the BluePair mechanism is that it differs fundamentally from previously described fluorescence-modulating nanobodies^22^. Earlier studies of GFP enhancer and minimizer nanobodies demonstrated that fluorescence modulation results from local rearrangements of the chromophore environment, particularly changes in hydrogen-bonding interactions that influence chromophore ionization^22^. In contrast, despite examining structures across a broad pH range and multiple binding states, we detected essentially no changes in the chromophore itself, its surrounding residues, or its associated water network. Instead, the structural, comparative, and mutational data converge on a model in which BluePair regulates solvent accessibility to the chromophore through a surface channel located adjacent to the phenolic hydroxyl group. Thus, unlike previously reported binders that rearrange the chromophore pocket, BluePair appears to modulate chromophore protonation through a remote structural mechanism.

The cooperative nature of the BluePair effect provides additional support for this model. Bb1 and Bb2 bind on opposite sides of the proposed proton-relay channel and undergo mutual rigid-body rearrangements upon simultaneous binding. We propose that these motions stabilize an open-channel conformation, analogous to a molecular retractor that maintains solvent access to the chromophore.

BluePair binding appears to exert effects beyond simply altering chromophore protonation. At acidic pH, where the chromophore is already predominantly protonated, BluePair-bound TGP exhibits stronger blue fluorescence than free TGP (**Fig. 1i**). One possible explanation is that nanobody binding rigidifies the β-can surface surrounding the solvation channel, thereby reducing non-radiative decay pathways. Although the chromophore environment itself remains structurally unchanged, subtle alterations in local dynamics may increase the quantum yield of the protonated chromophore and contribute to the enhanced blue fluorescence observed upon BluePair binding.

Beyond its mechanistic implications, BluePair offers practical advantages as a biological imaging tool. Unlike previously reported fluorescence-modulating binders that rely primarily on changes in fluorescence intensity^22^, BluePair generates a readily detectable shift from green to blue emission. Such a color-based readout is inherently less sensitive to variations in protein expression, illumination, and imaging conditions, and may be particularly advantageous in applications such as confocal microscopy, where photobleaching can complicate quantitative intensity measurements^45^.

BluePair also enabled the development of a pathway-specific screening assay for GPI-anchor biosynthesis. Although the fluorescence changes observed in yeast cells were smaller than those measured with purified protein, the assay readily distinguished intact from disrupted pathway activity. The reduced dynamic range likely reflects incomplete accessibility of surface-displayed TGP within the highly glycosylated yeast cell wall. In addition, the partial fluorescence quenching observed in E1210-treated cells during plate imaging may arise from TGP molecules secreted into the culture medium, where they remain accessible to BluePair despite inhibition of GPI-anchor biosynthesis. Consistent with this interpretation, the residual quenching was not detected by flow cytometry, which selectively measures cell-associated fluorescence. In practice, these complementary formats could be used in tandem, with rapid plate imaging serving as a primary high-throughput screening assay and flow cytometry providing an orthogonal secondary assay to validate candidate compounds. Together, these results demonstrate that BluePair can translate changes in protein accessibility into a quantitative cellular readout, extending its utility beyond imaging applications to functional screening and reporter development.

Taken together, our findings establish a nanobody-based strategy for controlling fluorescent protein color output through modulation of chromophore protonation. More broadly, BluePair illustrates how cooperative molecular recognition can be harnessed to regulate fluorescent protein photophysics without directly perturbing the chromophore pocket itself. We anticipate that the BluePair-TGP system will facilitate future applications in cell biology, synthetic biology, and drug discovery, particularly for monitoring protein trafficking, compartment-specific localization, regulated protein accessibility, and other dynamic cellular processes.

## METHODS

### Molecular Biology

The expression constructs for TGP and the sybodies used for crystallization were based on those described previously^38^, except that TGP was engineered with the monomerizing mutations R14A and R209D.

For tamoxifen-induced relocalization assays, DNA encoding residues TGP (residues 1-218), a GS linker (SGGGSGGG), the steroid-binding domain of the human estrogen receptor (ER_283-595_) were Gibson-assembled into a modified pcDNA3.0 vector containing an N-terminal Hemagglutinin (HA) tag (YPYDVPDYA). The CMV promoter was replaced with the EF1α promoter by Gibson assembly^46^. Three mutations (C400V/M453A/L544A) previously reported^47^ to enhance tamoxifen sensitivity and specificity were subsequently introduced into ER_283-595_. The resulting construct was designated plasmid pcDNA3.0-TGP-mER_283-595_.

To generate the BluePair expression construct, DNA fragments encoding the SV40 nuclear localization signal (NLS, PKKKRKV), Bb1, a 30-residue long GS linker, Bb2, a 6-residue GS linker, and mCherry (Uniprot ID A0A366VY15 with mutations W148S, I166V, Q168Y and I202R)^48^ were Gibson-assembled into the lentiviral vector pLX208. The resulting plasmid was designated pLX208-BluePair^NLS^.

For surface display of GPI-anchored TGP, four DNA fragments were generated by PCR: i) GAL promoter amplified from pYG^49^; ii) a fragment encoding the α-factor, TGP, an HA tag, a 649-residue talk region, and a C-terminal GPI-anchoring signal amplified from pYDS649HM^26^; iii) CYC1 terminator amplified from pYG^49^; and iv) the PCR-linearized pRS306. The fragments were designed with *BspM*I recognition sites and compatible overhangs to enable directional assembly. Synonymous mutations were introduced into the TGP coding sequence to remove an internal *EcoR*V site. The resulting plasmid was designated pYD-TGP^GPI^. All constructs were verified by Sanger DNA sequencing.

### Sybody screening

*Escherichia coli* MC1061 cells were transformed with a pSb-init sybody library previously enriched by two rounds of phage display against TGP^37^. Individual colonies were cultured in 1.2-mL terrific broth (TB) supplemented with 25 μg/mL chloramphenicol in deep-well 96-well plates at 37 °C with shaking at 300 rpm for 4 h. Cultures were diluted 1:20 into fresh medium and grown for 2 h at 37 °C followed by 1.5 h at 22 °C. Protein expression was induced with 0.02% (w/v) arabinose and continued for 17 h.

Periplasmic extracts were prepared by resuspending harvested cells in 100 μL of extraction buffer containing 20% (w/v) sucrose, 0.5 mM EDTA, 0.5 μg/mL lysozyme, and 50 mM Tris-HCl (pH 8.0), followed by incubation at room temperature (RT, 20– 22 °C) with shaking (400 rpm) for 30 min. Samples were then diluted with 900 μL of buffer containing 1 mM MgCl_2_, 150 mM NaCl, and 36 mM Tris-HCl (pH 7.4). Periplasmic extracts were collected by centrifugation at 3,220 g for 30 min at 4 °C. For fluorescence screening, 10 μL of purified TGP (70 μg/mL) was dispensed into each well of a 96-well plate and mixed with 80 μL of periplasmic extract. Fluorescence was measured using a SpectraMax M2e plate reader (Molecular Devices) with excitation and emission wavelengths of 482 and 508 nm, respectively. Clones producing the largest reductions in TGP fluorescence were selected for further characterization.

### Purification of TGP

TGP was expressed in *E. coli* BL21 DE3 as a C-terminally hexa-histidine-tagged protein. Cells carrying the plasmid pETSG^49^ was induced at OD_600_ of 0.6–0.8 for 20 h at 20 °C with 1 mM isopropyl-β-_D_-thiogalactopyranoside (IPTG). Cells were suspended in Buffer A (150 mM NaCl, 50 mM HEPES pH 7.5) supplemented with 1 mM PMSF. Cell lysate prepared by sonication was clarified by centrifugation at 20,000 × g for 15 min at 4 °C. The supernatant was heated at 65 °C for 15 min followed by centrifugation at 20,000 × g for 15 min at 4 °C to remove most contaminant proteins. The supernatant was incubated with 0.6 mL of Ni-NTA slurry for 1 h. The beads were loaded into a gravity column and washed with 20 column volume (CV) of 30 mM imidazole in Buffer A before being eluted using 400 mM imidazole in Buffer A. TGP was quantified using A_280_ measured on a Nanodrop spectrophotometer with the theoretical molar extinction coefficient of 31,985 M^-1^ cm^-1^.

### Purification of sybody

Sybodies were expressed in *E. coli* as a C-terminally His-tagged proteins. MC1061 cells carrying the plasmid pSB-init with various sybody-encoding sequences were induced with 0.02 %(w/v) arabinose at OD_600_ of 0.6–0.8 for 20 h at 22 °C. Cells were lysed by osmotic burst. Briefly, cells were resuspended in 20 mL hyperosmolarity TES buffer (0.5 M sucrose, 0.5 mM EDTA, and 0.2 M Tris-HCl pH 8.0) for dehydration at 4 °C for 0.5 h. Cells were then rehydrated abruptly by diluting into 40 mL of ice-cold MilliQ H_2_O at 4 °C for 1 h. Periplasmic extracts were harvested by centrifugation at 20,000 × g at 4 °C for 30 min. The supernatant was adjusted to contain 150 mM of NaCl, 2 mM of MgCl_2_, and 20 mM of imidazole, before being incubated with 2 mL of Ni-NTA resin pre-equilibrated with 20 mM imidazole in Buffer B (150 mM NaCl and 20 mM HEPES pH 7.5). After 1.5 h of batch binding, the resin was packed into a gravity column and washed with 20 CV of Buffer B supplemented with 30 mM of imidazole. Sybodies were eluted using 250 mM imidazole in Buffer B, and quantified using absorbance at 280 nm measured on a Nanodrop machine with a molar extinction coefficient of 27,055 M^-1^ cm^-1^ for Bb1 and 37,025 M^-1^ cm^-1^ for Bb2.

### Spectroscopy

All spectrophotometric measurements were carried out at RT. Unless otherwise indicated, proteins were prepared in buffer containing 150 mM NaCl and 10 mM HEPES (pH 7.5). Spectra were baseline-corrected using protein-free buffer. Data were collected from three independently prepared samples.

Absorbance spectra were recorded using 170 μL of TGP (0.3 mg/mL) in a half-area 96-well plate (Corning 3679) with an optical path length equivalent to 1 cm. Nanobodies were added at a 2:1 molar ratio relative to TGP where indicated. Spectra were recorded from 350–550 nm at 1-nm intervals using a SpectraMax M2e plate reader (Molecular Devices).

Fluorescence measurements were performed in a 3-mm quartz cuvette (Hellma 105.251-QS) using a Cary Eclipse spectrofluorometer (Agilent Technologies). For green fluorescence measurements, TGP (0.03 mg/mL) was excited at 493 nm and emission spectra were recorded from 500–520 nm. Excitation spectra were collected from 505–470 nm while monitoring emission at 510 nm. For blue fluorescence measurements, TGP (0.3 mg/mL) was excited at 386 nm and emission spectra were recorded from 440–600 nm. Excitation spectra were collected from 410–350 nm while monitoring emission at 457 nm. Excitation and emission slit widths corresponded to a spectral bandwidth of 5 nm.

For pH titration experiments, TGP (1.92 mg/mL) or preformed TGP-nanobody complexes (1:2 molar ratio of TGP) were diluted 50-fold into 0.1 M buffer adjusted to the desired pH. The following buffer systems were used: acetate (pH 4.4–5.0), citrate (pH 5.2–5.8), MES (pH 6.0–6.8), HEPES (pH 7.0–7.8), Tris (pH 8.0–8.8), and glycine (pH 9.0–9.4).

### Cell culture and tamoxifen-induced nuclear translocation assay

HEK-293T cells (3×10^6^) were cultured in a 6-cm dish for 1 day to reach 50-80% confluency. Lentiviral particles were produced by co-transfecting HEK293T cells with pLX208-BluePair^NLS^ (2.5 μg), psPAX2 (1.9 μg; Addgene #12260), and pMD2.G (0.6 μg; Addgene #12259) using Lipofectamine 3000 (Thermo Fisher Scientific) according to the manufacturer’s instructions. Viral supernatants were collected 24 h after transfection, clarified by filtration through a 0.45-μm filter, and used to infect fresh HEK293T cells in the presence of 8 μg/mL polybrene (Sigma). After 48 h, stable integrants were selected with hygromycin (100 μg/mL).

For relocalization assays, stable BluePair-NLS cells were cultured in 12-well plates and transiently transfected with pcDNA3.0-TGP-mER_283–595_ using polyethylenimine (PEI; Cat. 23966-1, Polysciences). Briefly, 1 μg plasmid DNA was mixed with 2 μg PEI in Opti-MEM and incubated at room temperature for 15 min before addition to cells. Valproic acid (2 mM; Cat. P4543, Sigma) was added immediately after transfection to enhance protein expression.

Twenty-four hours after transfection, cells were detached with 0.1% trypsin, replated onto glass-bottom imaging dishes (Cat. 801001, Nest Scientific), and treated with either vehicle (0.5% DMSO) or 4-hydroxytamoxifen (4-HT; Cat. HY-16950, MedChemExpress). Cells were imaged 16 h later using a Nikon A1-SHR-LFOV confocal microscope equipped with a 63× oil-immersion objective. Fluorescence was recorded using 405-nm, 488-nm, and 561-nm laser excitation for blue, green, and red channels, respectively.

### GPI-AP report assay

Competent *Saccharomyces cerevisiae* YPH500 (*MATα ura3-52 lys2-801_amber ade2-101_ochre trp1-Δ63 his1-Δ200 leu2-Δ1*) cells were transformed with *EcoR*V-linearized pYD-TGP^GPI^ using the LiCl heat-shock method. Transformants were selected on synthetic defined (SD) agar lacking uracil (2 %(w/v) agar, 2 %(w/v) glucose, 0.67 %(w/v) Yeast nitrogen base (YNB, Cat. 291930, BD Biosciences) and amino acid supplements).

A single colony was inoculated into SD medium supplemented with 2 %(w/v) glucose and cultured overnight. Cells were diluted into SD medium supplemented with 2 %(w/v) raffinose to an OD_600_ of 0.15 and grown to OD_600_ of approximately 0.8. Expression of TGP^GPI^ was induced by addition of 2 % (w/v) galactose. Cultures were incubated for 20 h at 20 °C with shaking at 200 rpm in the presence of either vehicle (DMSO) or 1 μM E1210.

For flow cytometry analysis, approximately 1 × 10^6^ cells (∼30 μL culture) were diluted into 0.5 mL Phosphate-Buffered Saline (PBS). Sb44 or BluePair was added to a final concentration of 0.1 mM and incubated with cells for 20 min at RT. Fluorescence was analyzed on a NovoCyte Quanteon flow cytometer (Agilent) using 488-nm excitation and 525-nm emission detection. Data were processed using FlowJo software (version v10.8.1, BD Life Sciences).

For fluorescence imaging, yeast cultures were adjusted to 120 mM Tris-HCl (pH 8.0) and transferred to a black 96-well plate (Cat. 3880, Corning). Plates were imaged using an Amersham Typhoon 5 biomolecular imager (Cytiva), and fluorescence intensities for individual wells were quantified by densitometric analysis in ImageJ (version 1.51).

### Crystallization

Sitting-drop vapor diffusion crystallization trials were set up using a Gryphon crystallization robot (Art Robbins Instruments). Protein samples (12 mg/mL) were mixed 1:1 (v/v) with reservoir solution in Swissci 96-well sitting-drop plates (Cat96T-UVP, Swissci). Plates were placed in a 20-°C incubator for crystal growth.

The precipitant solutions were listed as follows. TGP at pH 4.5: 20% (v/v) 1,4-butanediol, 0.1 M sodium acetate pH 4.5; TGP at pH 7.0: 10 % (w/v) PEG 8000, 0.2 M MgCl_2_, 0.1 M Tris-HCl pH 7.0; The Bb1-TGP complex at pH 7.0: 25% (w/v) PEG 1500, 0.1 M sodium propionate/sodium cacodylate/BisTris propane-HCl (molar ratio 2:1:2) pH 7.0; The Bb2-TGP complex at pH 8.0: 20 %(w/v) PEG 4000, 0.1 M Tris-HCl pH 8.0; the Bb1-Bb2-Sb44-TGP complex at pH 7.2: 0.82 M (NH_4_)_2_SO_4_, 11.8 %(w/v) glycerol, 0.1 M Tris-HCl pH 7.2; The Bb1-Bb2-Sb44-TGP at pH 8.5: 1.64 M (NH_4_)_2_SO_4_, 15.3 %(w/v) glycerol, 0.1 M Tris-HCl pH 8.5; The Bb1-Bb2-Sb44-TGP at pH 9.0, 1.79 M (NH_4_)_2_SO_4_, 12.3 %(v/v) glycerol, 0.1 M Tris-HCl pH 9.0.

To obtain crystals of Bb1-Bb2-Sb44-TGP at pH 5.5, crystals initially grown at pH 7.2 were transferred stepwise into a soaking solution containing 1.79 M (NH_4_)_2_SO_4_, 12.3% (w/v) glycerol, and 0.1 M MES-NaOH (pH 5.5). Crystals were soaked four times in 1-μL drops for 60–90 s per transfer before cryocooling in liquid nitrogen.

Cryoprotection was achieved by supplementing mother liquor with glycerol. Final glycerol concentrations were 15% (v/v) for TGP crystals at pH 4.5, 20% (v/v) for TGP crystals at pH 7.0, 5% (v/v) for Bb1–TGP crystals, 10% (v/v) for Bb2–TGP crystals, and 15% (v/v) for all Bb1–Bb2–Sb44–TGP crystals.

### Fluorescence imaging of crystals

Crystal images were taken under an Olympus BX53 microscope. Bright-field images were captured with an ND6 (neutral density) filter using a fixed illumination intensity and an exposure time of 3.4 ms.

Blue fluorescence images were acquired using a U-FUW filter set (excitation filter BP340–390, dichroic mirror DM410, and emission filter BA420-IF), whereas green fluorescence images were acquired using a U-FBWA filter set (excitation filter BP460– 495, dichroic mirror DM505, and emission filter BA510-IF). To enable qualitative comparison of fluorescence intensities, all fluorescence images were collected without black balance correction using identical acquisition settings. Gain and contrast were fixed at 1 and 3, respectively, with exposure times of 3.92 ms for blue fluorescence and 1.3 ms for green fluorescence.

### Data Processing

X-ray diffraction data were collected at the BL18U1, BL19U1, or BL10U2 beamlines of National Facility for Protein Science in Shanghai (NFPS) at Shanghai Synchrotron Radiation Facility. Diffractions images were recorded using either a Dectris Pilatus 6M detector (BL18U1 and BL19U1) or an Eiger X 16M detector (BL10U2). Data were processed either automatically by the Aquarium system^50^ or manually using XDS^51^.

### Structure determination and refinement

Structures were solved by molecular replacement using Phaser^52^ with published TGP and sybody models^38^ as search models. Initial models were iteratively built using Coot^53^ with incrementally improved maps generated in Phenix^54^. Structures were refined using Phenix.

## DATA AVAILABILITY

Structural factors and coordinates for the models generated in this study have been deposited in the PDB under the following accession codes: Bb1-TGP: 28CA; Bb2-TGP: 28BZ; Bb1-Bb2-Sb44-TGP pH 5.5: 28CE; Bb1-Bb2-Sb44-TGP pH 7.2: 45KJ; Bb1-Bb2-Sb44-TGP pH 8.5: 28CC; Bb1-Bb2-Sb44-TGP pH 9.0: 28CD; TGP pH 4.5: 28BW; TGP pH 7.0: 28BY.

## ACKNOWLEDGEMENT

We thank the staff scientists at the beamlines BL18U1, BL19U1, and BL10U2 at the Shanghai Synchrotron Radiation Facility for assistance during the data collection. We thank Prof. Markus Seeger and Dr. Cedric Hutter at the University of Zurich for providing the sybody libraries and for their guidance in sybody screening. This work has been supported by the National Natural Science Foundation of China (W2412096 & 32471246, D.L.; 32571459, T.L.) and the start-up funds from Sun Yat-sen University. We thank the staff in Medical Public Platform, Sun Yat-sen University.

## AUTHOR CONTRIBUTION

T.L. performed spectrum characterization, designed cellular assays, analyzed data, and supervised sybody selection. A.N. screened sybodies and performed crystallization. A.N. collected diffraction data with assistance from Z.Y. W.W. assisted with nanobody characterization. D.L. conceptualized the project, processed structural data, determined and refined structures, and wrote the paper with inputs from T.L..

## Supplementary Information

### Supplementary Figure

**Fig. S1.**
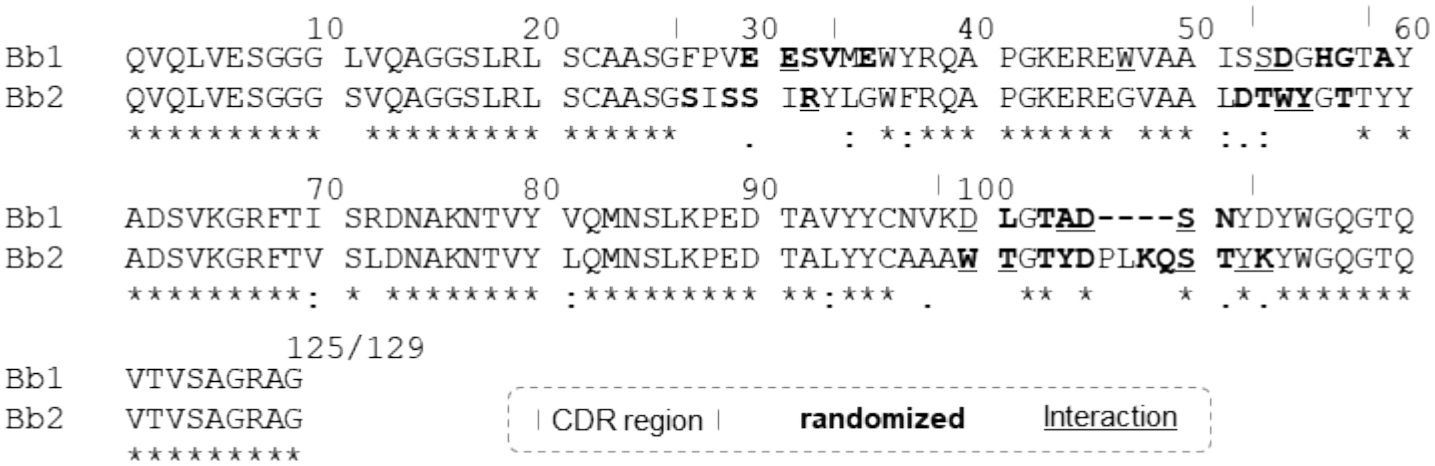
Sequence alignment of Bb1 and Bb2. CDR regions, randomized positions, and residues involved in TGP interactions are highlighted as indicated. Asterisks, colons, and dots denote identical, conserved, and semi-conserved residues, respectively.

**Fig. S2.**
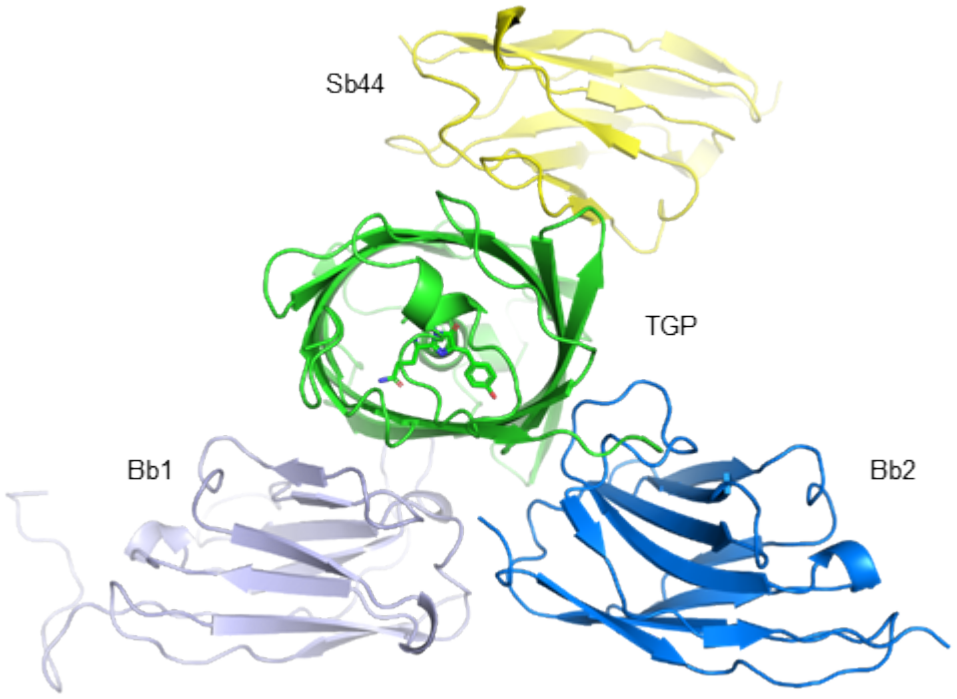
Structure of the TGP-Bb1-Bb2-Sb44 complex.

**Fig. S3.**
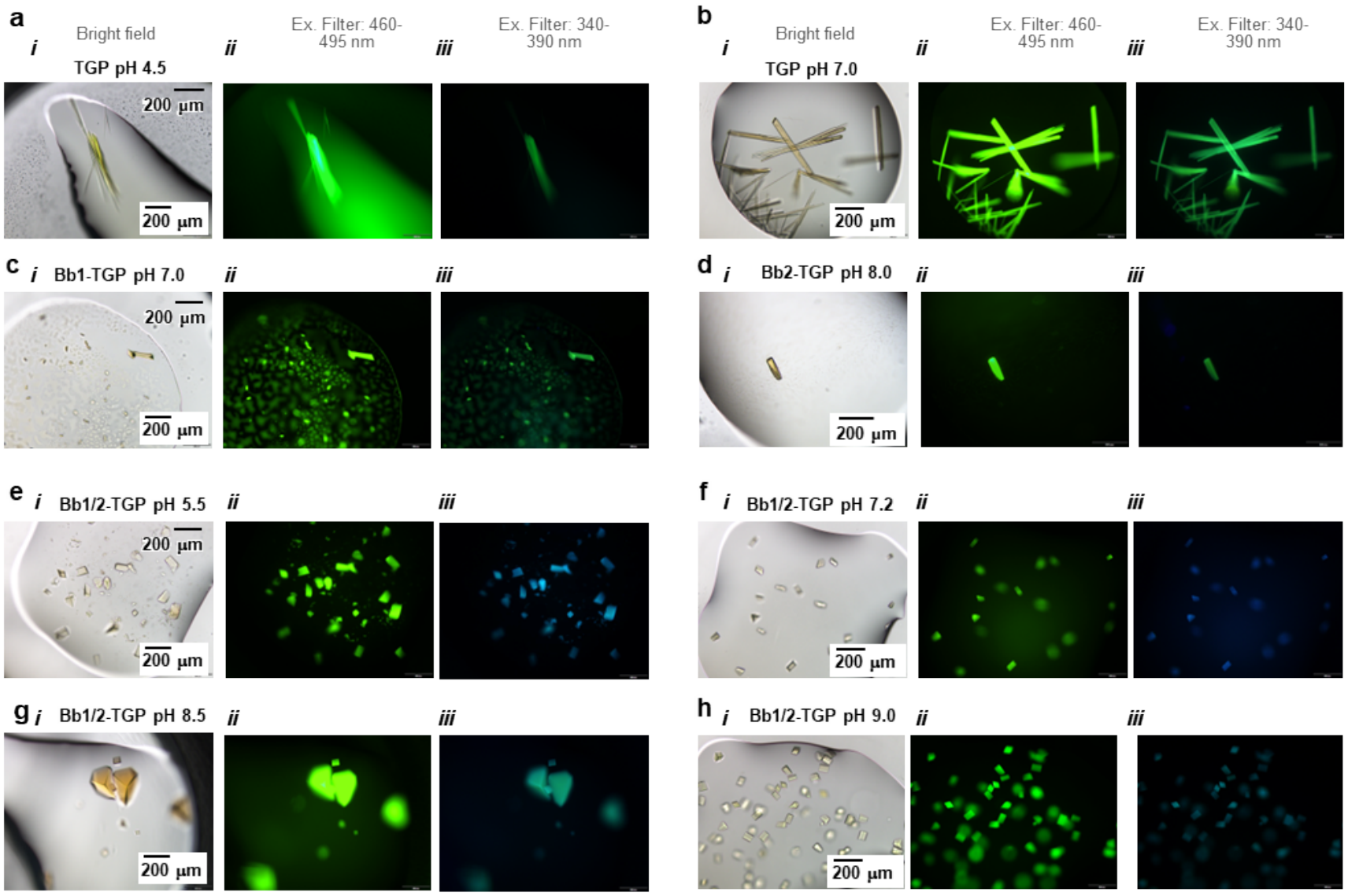
Fluorescence imaging of TGP crystals. **a-h** Bright field and fluorescence images of TGP crystals under the indicated pH conditions and nanobody-bound states. The images presented in Fig. 3b are cropped from the corresponding panels shown here.

**Fig. S4.**
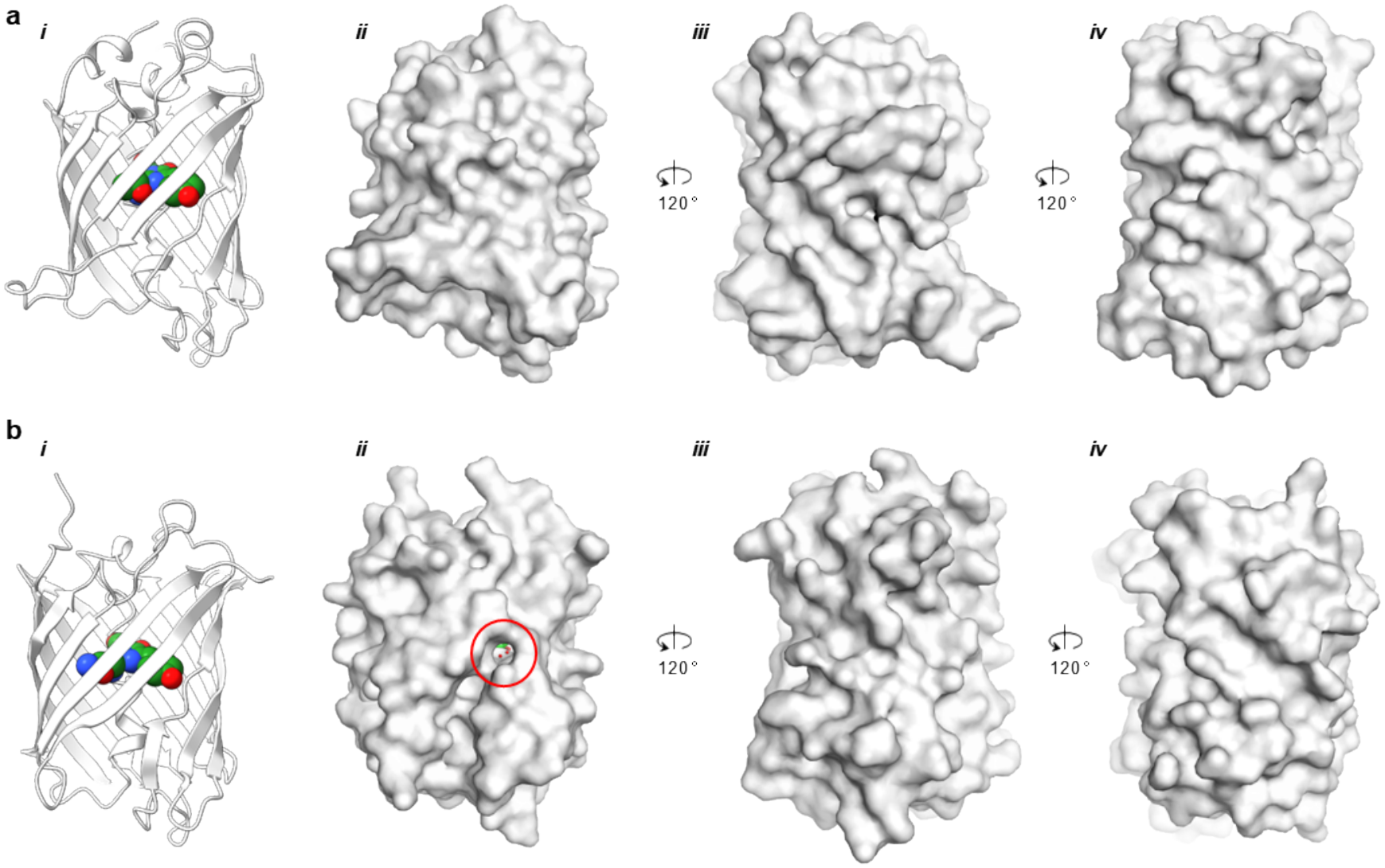
Comparison of GFP and TGP structures. **a, b** Structural views of GFP (**a**) and TGP (**b**) highlighting differences in β-barrel architecture. The indicated GFP structure (PDB entry ID 1EMG)^55^ and the TGP structure determined at pH 7.0 in this study were used.

**Fig. S5.**
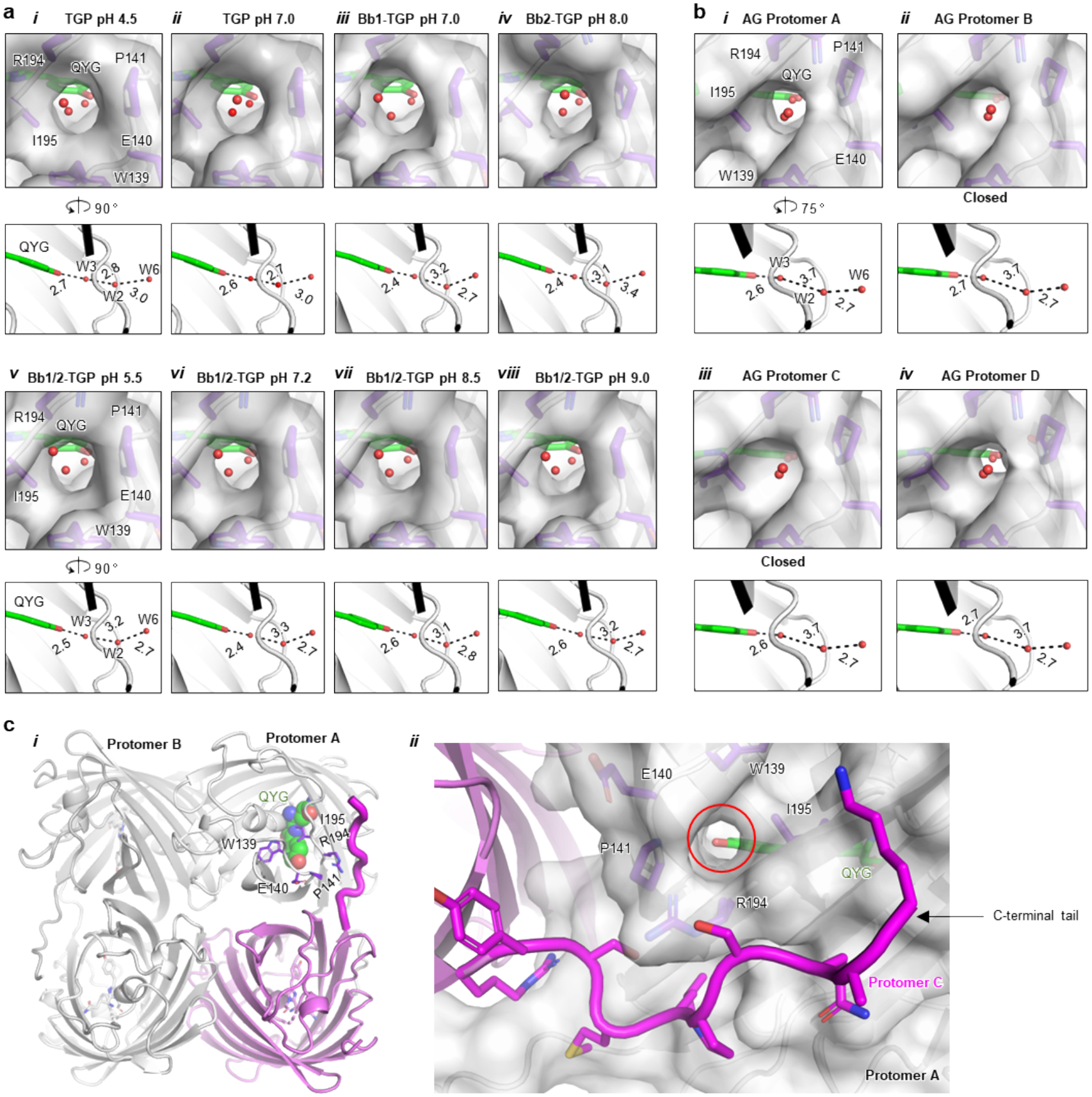
Structural comparison of the proposed proton-relay channel. **a** Expanded views of the channel in the TGP structures determined in this study. **b** Corresponding region in wild-type Azami Green (AG; PDB entry ID 8I4J)^35^. **c** Tetrameric AG structure (left) and enlarged view of the channel region (right). Structural features discussed in the text are labeled.

**Fig. S6.**
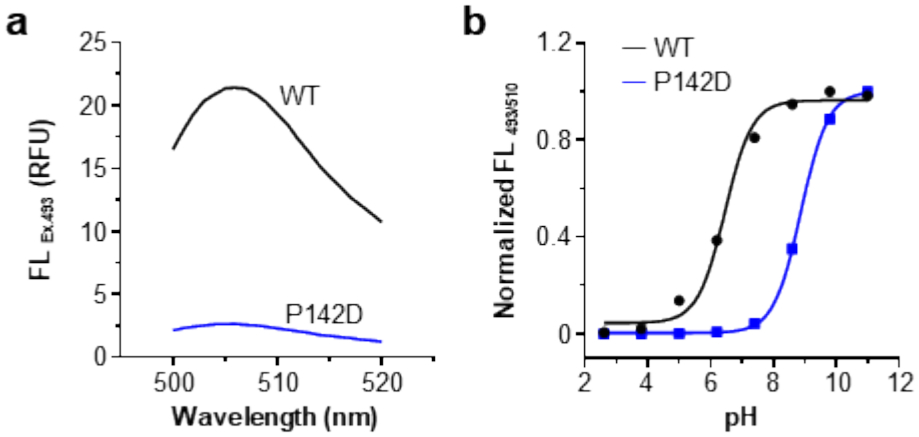
Fluorescence properties of the TGP P141D mutant. **a** Emission spectra of wild-type TGP (black) and the P141D mutant (blue). **b** pH titration curves of wild-type TGP (black) and the P141D mutant (blue).

**Fig. S7.**
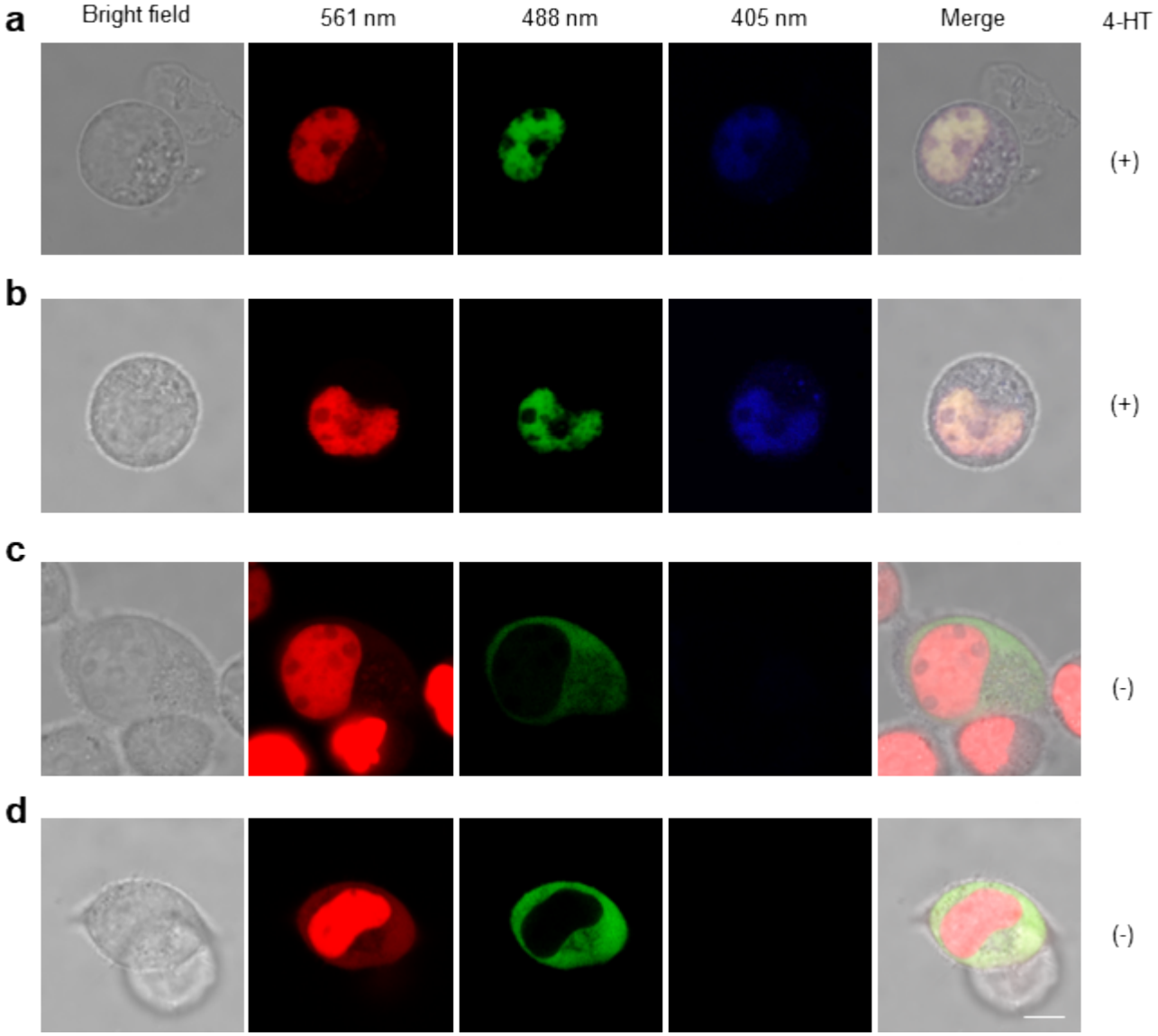
Monitoring stimulus-induced protein relocalization using the BluePair– TGP system. **a-d** Bright field and fluorescence images of cells treated with (**a, b**) or without (**c, d**) 4-hydroxyl tamoxifen (4-HT). Blue fluorescence reports interaction between TGP and nuclear-localized BluePair following ligand-induced nuclear translocation. Bar, 10 μm.

### Supplementary Table

**Table S1.** Data collection and refinement statistics.

|  | Bb1-TGP | Bb2-TGP | Bb1-Bb2-Sb44-TGP pH 5.5 | Bb1-Bb2-Sb44-TGP pH 7.2 | Bb1-Bb2-Sb44-TGP 8.5 | Bb1-Bb2-Sb44-TGP pH 9.0 | TGP pH 4.5 | TGP pH 7.0 |
|---|---|---|---|---|---|---|---|---|
| **Data collection** |  |  |  |  |  |  |  |  |
| Space group | *C*2 | *P*2<sub>1</sub>2<sub>1</sub>2<sub>1</sub> | *I*222 | *I*222 | *I*222 | *I*222 | *C2* | *C*2 |
| Cell dimensions |  |  |  |  |  |  |  |  |
| *a*, *b*, *c* (Å) | 196.95, 45.10, 89.38 | 67.56, 75.20, 149.28 | 107.58, 133.31, 142.03 | 107.66, 132.86, 141.44 | 108.32, 132.47, 141.28 | 109.14, 132.94, 141.59 | 75.24, 68.64, 58.57 | 75.01, 68.53, 58.46 |
| *α,β, γ* (°) | 90, 113.47, 90 | 90, 90, 90 | 90, 90, 90 | 90, 90, 90 | 90, 90, 90 | 90, 90, 90 | 90, 127.58, 90 | 90, 127.66, 90 |
| Wavelength (Å) | 0.97853 | 0.97853 | 0.97923 | 0.85510 | 0.97919 | 0.97923 | 0.97923 | 0.85510 |
| Resolution (Å) | 81.98–2.17 (2.29–2.17)<sup>*a*</sup> | 74.64–1.93 (2.03–1.93) | 47.06–1.79 (1.86–1.79) | 42.83–1.94 (1.99–1.94) | 34.32–1.91 (1.96–1.91) | 48.46–1.80) (1.86–1.80) | 37.59–1.70 (1.76–1.70) | 44.88–1.65 (1.74–1.65) |
| *R*<sub>merge</sub> | 0.077 (0.520) | 0.084 (0.980) | 0.219 (2.945) | 0.126 (1.616) | 0.053 (0.978) | 0.418 (2.414) | 0.137 (0.962) | 0.095 (0.687) |
| *R*<sub>pim</sub> | 0.043 (0.295) | 0.025 (0.288) | 0.044 (0.059) | 0.038 (0.473) | 0.025 (0.442) | 0.104 (0.612) | 0.069 (0.493) | 0.043 (0.306) |
| *I*/σ*I* | 11.7 (2.3) | 18.9 (2.4) | 16.5 (2.3) | 10.8 (1.8) | 15.7 (2.0) | 5.7 (2.1) | 9.6 (2.5) | 10.3 (2.5) |
| Completeness (%) | 99.4 (99.14) | 92.1 (99.2) | 99.8 (98.7) | 100.0 (100.0) | 99.9 (99.7) | 99.8 (99.3) | 96.2 (83.5) | 96.7 (96.0) |
| Multiplicity | 4.7 (4.8) | 12.5 (13.2) | 25.7 (25.6) | 13.0 (13.6) | 6.6 (6.7) | 17.1 (16.1) | 4.8 (4.6) | 6.7 (6.9) |
| *CC*\* <sup>*b*</sup> | 0.999 (0.963) | 0.999 (0.964) | 1 (0.704) | 0.999 (0.889) | 0.999 (0.888) | 0.997 (0.608) | 0.999 (0.943) | 0.999 (0.974) |
| **Refinement** |  |  |  |  |  |  |  |  |
| No. reflections | 38,285 | 53,253 | 95,058 | 75,042 | 78,586 | 95,144 | 25,047 | 27,247 |
| *R*<sub>work</sub> / *R*<sub>free</sub> | 0.1698/0.2102 | 0.1791/0.2159 | 0.1903/0.2254 | 0.1606/0.1791 | 0.1510/0.1844 | 0.2335/0.2589 | 0.1701/0.1940 | 0.1500/0.1793 |
| No. atoms | 5,809 | 6,049 | 5,348 | 5,190 | 5,269 | 5,442 | 2,075 | 2,110 |
| Protein | 5,378 | 5,585 | 4,694 | 4,686 | 4,685 | 4,703 | 1,811 | 1,818 |
| Ligands | 54 | 55 | 162 | 153 | 174 | 177 | 24 | 50 |
| Water | 377 | 409 | 492 | 351 | 410 | 562 | 240 | 242 |
| No. residues | 673 | 692 | 607 | 610 | 603 | 608 | 217 | 219 |
| B-factors (Å<sup>2</sup>) | 45.36 | 42.27 | 38.58 | 53.20 | 53.33 | 34.71 | 23.94 | 27.90 |
| Protein | 45.57 | 43.06 | 36.42 | 51.98 | 52.13 | 32.60 | 22.53 | 26.34 |
| Ligands | 33.69 | 38.32 | 76.35 | 82.52 | 74.23 | 72.61 | 14.56 | 38.97 |
| Water | 44.03 | 46.83 | 46.75 | 56.66 | 58.22 | 40.41 | 35.45 | 37.39 |
| R.m.s deviations |  |  |  |  |  |  |  |  |
| Bond lengths (Å) | 0.008 | 0.006 | 0.012 | 0.015 | 0.019 | 0.005 | 0.011 | 0.013 |
| Bond angles (°) | 1.18 | 0.86 | 1.17 | 1.36 | 1.50 | 0.78 | 1.05 | 1.30 |
| Ramachandran |  |  |  |  |  |  |  |  |
| Favoured (%) | 98.18 | 98.67 | 98.13 | 98.48 | 97.79 | 98.31 | 98.58 | 99.53 |
| Allowed (%) | 1.82 | 1.33 | 1.87 | 1.52 | 2.21 | 1.69 | 1.42 | 0.47 |
| Outlier (%) | 0 | 0 | 0 | 0 | 0 | 0 | 0 | 0 |
| **PDB ID** | 28CA | 28BZ | 28CE | 45KJ | 28CC | 28CD | 28BW | 28BY |

<sup>*b*</sup>Highest resolution shell is shown in parenthesis. <sup>*b*</sup>*CC*\* = $\sqrt{\frac{2CC_{1/2}}{1+CC_{1/2}}}$

